# Data-driven summary statistics and Bayesian model comparison enhance amortized Bayesian inference of whole-brain dynamical network models

**DOI:** 10.64898/2026.12.20.775560

**Authors:** Lennart Wicker, Stephan Grein, Xenia Kobeleva

**Affiliations:** Life and Medical Sciences (LIMES) Institute and Bonn Center for Mathematical Life Sciences, University of Bonn, Bonn, Germany; Department of Internal Medicine 5, Haematology and Oncology, Friedrich-Alexander-Universität Erlangen-Nürnberg and Universitätsklinikum Erlangen, 91054 Erlangen, Germany; Computational Neurology Group, Department of Neurostimulation, Institute of Neuroinformatics & Institute of Physiology, Medical Faculty, Ruhr University Bochum, Bochum, Germany

**Author notes:** These authors contributed equally to this work (Lennart Wicker, Stephan Grein).

## Abstract

In this paper, we introduce an adaptation of Bayesian parameter inference of whole-brain dynamical network models using amortized Bayesian inference (ABI). We have constructed an automated ABI workflow for parameter estimation of a whole-brain network model across different levels of model complexity, ranging from two to more than hundred estimated parameters. ABI is divided into a computationally intensive initial training phase to learn the mapping between parameters and data, and a fast (i.e., amortized) inference phase. This division, resulting in a fast inference phase, makes the approach particularly suitable for inferring parameters from large neuroimaging datasets without the need to retrain parameter inference or re-run the simulator for each data point. The innovation of our ABI workflow lies in the use of learned, data-driven summary statistics tailored to each model parameterization, combined with Bayesian model comparison to select the appropriate model complexity. Validation using both simulated and empirical fMRI data demonstrates that our approach has a similar computational cost as traditional grid search and is more efficient when many subjects or richer summary statistics are used, while providing full parameter uncertainty. Our findings highlight the potential of amortized inference and data-driven descriptors of brain dynamics for real-time parameter estimation in computational neuroscience and personalized modeling.

## Introduction

Computational models of large-scale brain network dynamics, specifically dynamical whole-brain network models (WBMs), replicate resting-state functional brain activity by imposing dynamical activity on each brain network node through a neural mass modeling approach. The neural masses are coupled by structural fiber pathways obtained from diffusion-weighted magnetic resonance imaging (MRI), leading to synchronized brain activity across regions.

To ensure that whole-brain models (WBMs) accurately reflect characteristics of group or individual data in neuroscientific experiments, their parameters are typically optimized using a grid search across predefined parameter combinations. This process minimizes the statistical difference between simulated and empirical neural activity data, such as functional MRI or electroencephalography data, and parameter combinations with the smallest difference are chosen.

Grid search has three main limitations. First, it yields point estimates, providing limited information on the parameter space such as uncertainty quantification. Second, grid search scales exponentially with the number of parameters. Thus, multi-parameter combinations and large-scale neuro-imaging datasets are associated with high computational costs. As a result, to maintain feasibility, the number of inferred parameters is often reduced, e.g., by restricting parameters based on a priori hypotheses or assumptions on homogeneous parameters over the whole brain [1, 2], leading to less expressive models as compared to fully data-driven ones. Third, grid search has to be repeated for each dataset, rendering large-scale and fast inference of model parameters for multiple datasets infeasible.

As a potential solution to overcome these limitations, Amortized Bayesian inference (ABI) learns a mapping from observations to posterior distributions over model parameters by training on simulated data from the forward model, even for complex and high-dimensional parameter combinations [3, 4, 5]. We use ABI based on Amortized Neural posterior estimation ([6]), which uses a generative neural network to approximate the posterior *p*(*θ*|*x*) as *q_ϕ_*(*θ*|*x*), where *ϕ* are the weights of the neural network. ABI overcomes the fundamental computational cost inherent to approximate Bayesian computation and Markov Chain Monte Carlo methods by shifting the computational burden from the inference phase to the training phase. In particular, the main computational savings are gained at the inference phase, where model parameters can be rapidly inferred without the need to retrain, offering a valuable application for large-scale neuroimaging datasets.

Besides efficient inference, the choice of summary statistics is critical. More accurate and expressive summary statistics might further enhance biological realism of WBMs. Since point-based trajectory estimates do not capture stochastic features of neural activity, hypothesis-based (i.e., handcrafted) summary statistics describing the relevant network and dynamical features are typically used as fitting objectives. The most commonly used summary statistics describe static and dynamic network features, functional connectivity (FC), i.e., averaged over time, and dynamic FC (FCD), which describes how FC varies over time [1, 7]. However, a comparative evaluation of these summary statistics against other choices has not systematically been performed (see [8, 9] for alternative descriptors of dynamical networks). Alternatives, such as summary statistics derived from a data-driven dimensionality reduction of neural activity into a latent space, are still rarely used [10].

In this study, we propose methodological extensions of ABI to WBMs by employing a flexible Bayesian framework, i.e., as provided by BayesFlow [11], to construct an automated workflow for parameter estimation exemplified on a widely used WBM (i.e., Hopf model) across different levels of model complexity, i.e., with different numbers of inferred model parameters. Moreover, instead of relying on handcrafted summary statistics, which can have limitations in estimation accuracy and bias, we employ a data-driven summary network built from a convolutional neural network (CNN) to learn multidimensional descriptors of neural activity. To our knowledge, this is the first application of ABI with data-driven summary statistics on empirical whole-brain fMRI data comparing models with different levels of model complexity using Bayesian model comparison (BMC). ABI returns dataset-specific probability distributions over parameters and models, providing full uncertainty quantification in almost real time.

## Results

We extended ABI for WBMs by incorporating and validating two main methodological extensions, showcased with a widely used WBM based on a nonlinear Stuart–Landau oscillator to reproduce fMRI activity (i.e., the Hopf model) [1]. First, we used a learned summary network based on a CNN for parameter inference and second, we applied BMC to select the most probable model version across different levels of model complexity.

To briefly summarize our workflow, we first jointly trained a summary network and an invertible neural network on simulated BOLD-signals from the Hopf simulator to learn the mapping between simulated neural activity and parameter posteriors as shown in Figure 1. Once trained, it is possible to rapidly infer the posterior distribution for new data realizations (i.e., large-scale fMRI data).

**Figure 1:**
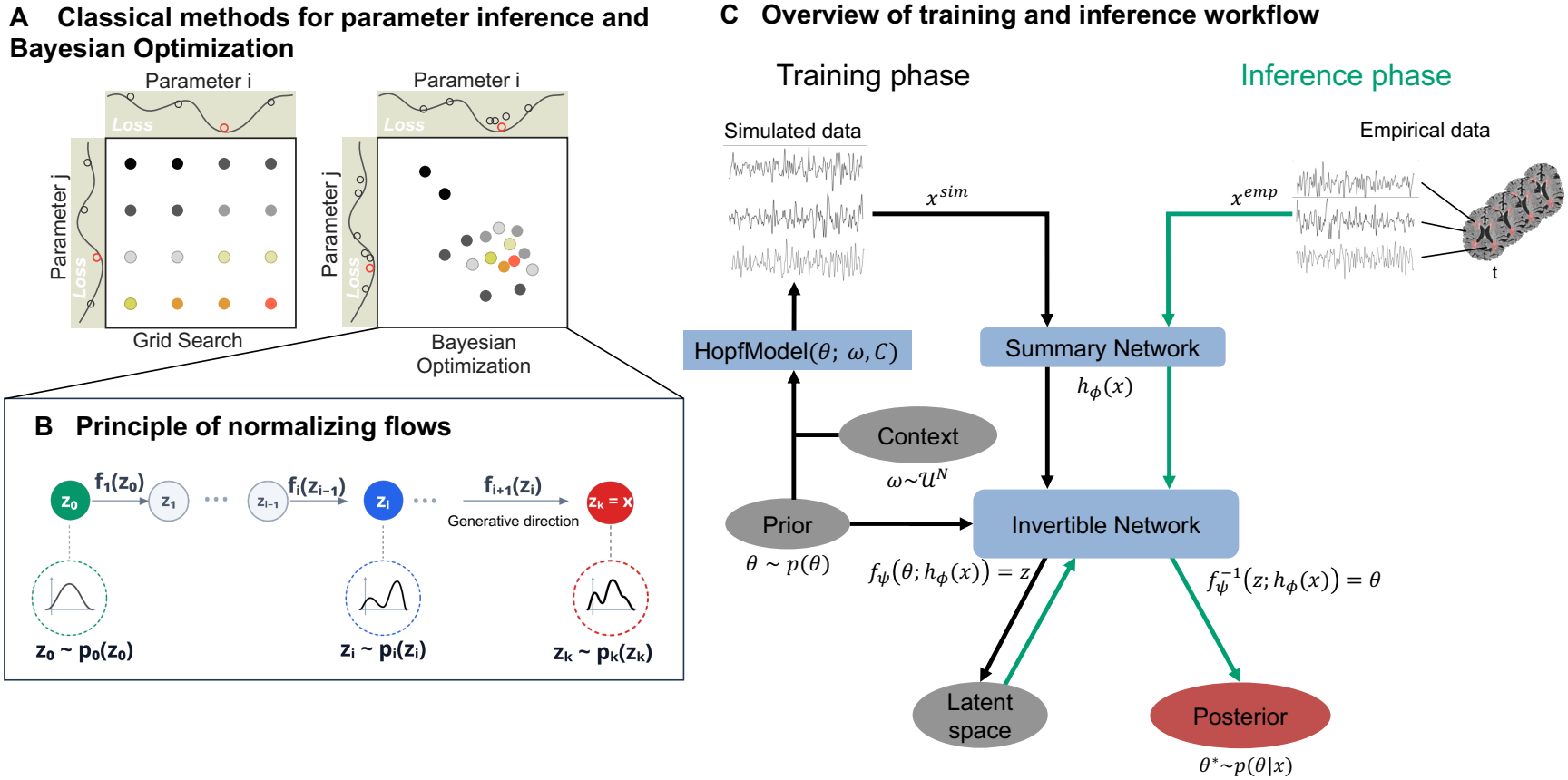
Bayesian workflow of neural posterior estimation for parameter estimation of whole brain models. Panels A-C provide an overview of the parameter estimation pipeline. A: Comparison of established strategies for parameter estimation of whole brain models, traditionally grid search methods are employed (or random grid search, not shown) which are computationally prohibitive for estimation of many parameters. B. Sketch of the fundamentals of the normalizing flow method (adapted from [12]), indicating the normalizing and generative directions and the transformation of probability distributions. If a normal prior is used, the term normalizing flow is ‘doubly accurate’ C: Amortized neural posterior estimation workflow using learned summary networks. Instead of relying on handcrafted, through expert knowledge designed, summary statistics, a summary network is learned (latent space representation). A heavy up-front training phase leads to amortization, i.e., inference phase is quasi instantaneous for new datasets.

### Adaptation of ABI requires integration of both inferred and estimated parameters

We considered several methodological challenges when generating training data to be used for ABI: WBMs usually consist of fixed, inferred, and estimated parameters [7], and we mimicked this constellation in our pipeline. We were mainly interested in inferring two parameters *θ* in the Hopf model: A bifurcation parameter *a* and global coupling parameter *G*. However, the model features two parameters estimated directly from the empirical data, i.e., the SC matrix *C* and the frequencies *ω_i_* of each brain region. As diffusion-weighted MRI to generate an individualized *C* is not always available in fMRI studies, we used an averaged SC that remains fixed during the training phase as well as during the inference phase. The intrinsic frequencies *ω_i_* are parameters that are directly computed from the individual bandpass-filtered fMRI time series as the peak frequencies of the power spectrum (*ω_i_* = 2*πf_i_*) [1]. To generate simulations in the training phase that are as close as possible to the empirical data, we sampled the intrinsic frequencies *ω_i_* from a uniform distribution U(0.008, 0.08) ∗ 2*π* for our forward model, reflecting the possible empirical frequency range bandpass-filtered between 0.008 Hz and 0.08 Hz).

We considered three different model architectures, that differ in the level of model complexity and heterogeneity of neural dynamics across brain regions. The first is a homogeneous parameterization in which all brain regions share a single bifurcation parameter a and one parameter G that scales the SC to determine the coupling strength between nodes (*θ* = (*a, G*)). In contrast, the heterogeneous model allows each brain region to possess its own bifurcation parameter, i.e. *θ* = (*a*_1_*, . . . , a_N_ , G*), which increases the number of inferred parameters to N+1 = 101, rendering inference more difficult [1]. As a third model, we developed a novel community architecture based on a modularity-optimized clustering of nodes according to their functional connectivity. Brain regions are thereby grouped into *K* communities, and all brain regions within a community share the same parameter. With this parametrisation we therefore estimate *θ* = (*a*_1_*, . . . , a_K_, G*).

### Parameter recovery across different model architectures

We analyzed parameter recovery using simulated data with known ground truth by plotting the posterior z-score versus posterior shrinkage for all three model architectures in Figure 2. For all three model architectures, all parameters are recovered well, as indicated by a low posterior z-score and a high posterior shrinkage for both, the bifurcation parameters *a* (*a_i_* in the community and heterogeneous case) and the coupling parameter *G*. To check for possible issues in the approximate posteriors (such as overfitting, bias, or autocorrelation), we performed Simulation-Based Calibration [13]. The resulting rank statistics, cf. Supplemental Figure S4, show no evidence of overfitting, bias, or autocorrelation in any of the trained model parameterizations.

**Figure 2:**
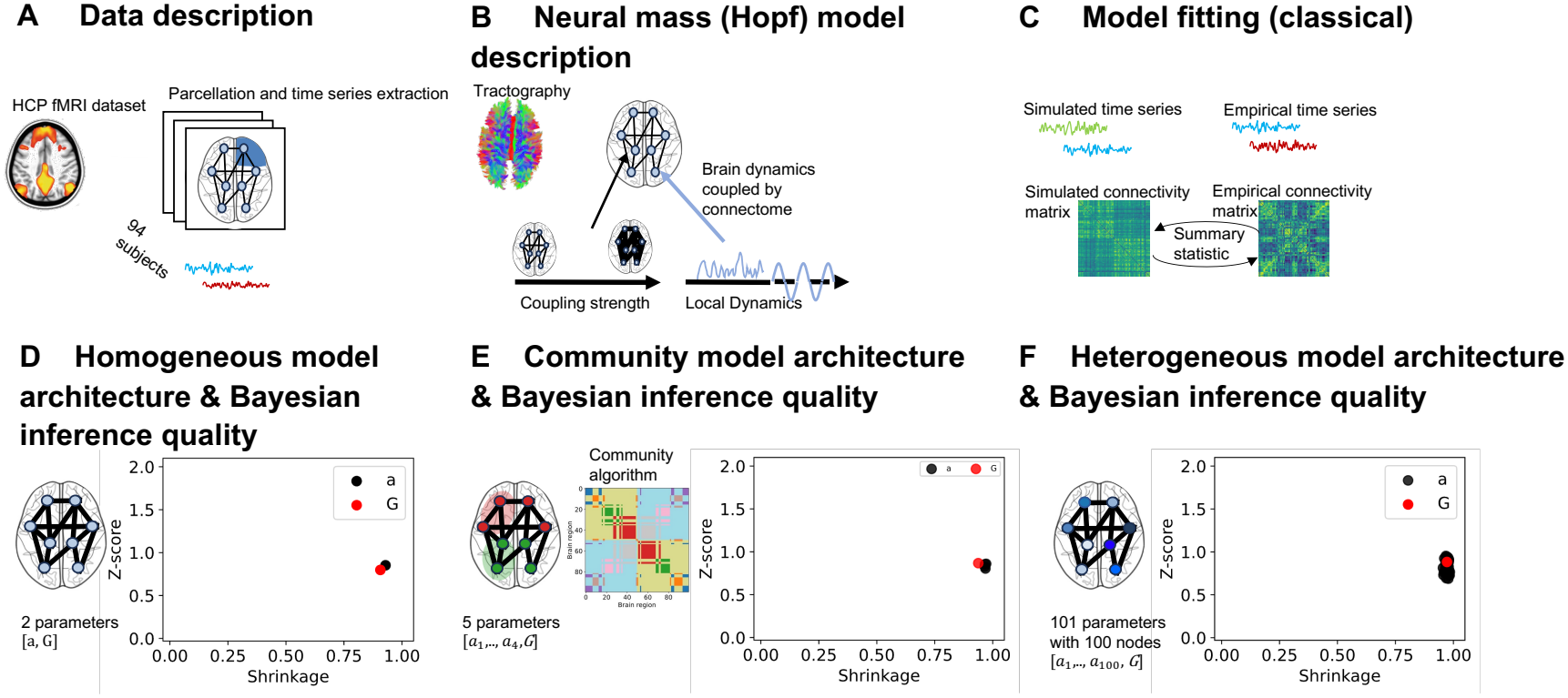
Whole-brain modeling overview and quality of inference for different model architectures (A) As a data basis, we used a high-quality resting-state fMRI dataset with 94 subjects from the Human Connectome Project (HCP). (B) The WBM contains 100 dynamical nodes based on a parcellation, which are connected via the SC. The SC is scaled by a global coupling factor G. The oscillatory dynamics of the model are influenced by the bifurcation parameters a. (C) Classical model fitting entails extracting summary metrics (like FC or FC dynamics) from the simulated and empirical time series, followed by a statistical comparison, resulting in a choice of model parameters that enhance statistical similarity. The model architecture can range from a homogeneous architecture with two global a & G parameters (D), a heterogeneous with node-wise a parameters (F), or a novel community architecture clustering the nodes modularity-based (E). Bayesian inference quality of parameters is estimated by the Z-score. A low Z-score indicates a small error from the ground truth, and posterior shrinkage (indicating how much the posterior contracts from the initial prior distribution). As seen in (D-F), all model architectures had comparable Z-scores and shrinkages.

### Summary Network as an expressive Alternative to handcrafted summary statistics

As classical, handcrafted summary statistics can be less expressive compared to data-driven ones, we decided to employ a data-driven summary network to automatically learn informative summary statistics from simulations and compare their performance to ABI using handcrafted summary statistics (Figure 3A). As a summary network, we used a convolutional neural network (CNN) consisting of dilated convolutional layers followed by a temporal pyramid pooling layer (TPP) [14] and a dense layer (Figure 3B and Supplementary Figure S2)). Our model architecture was based on the following considerations: We used dilated convolutions to increase the network receptive field in order to capture long-term dependencies in the fMRI time series. Instead of relying on a global max or average pooling layer, that produces a single value for each feature map of the CNN, we used a temporal pyramid pooling layer to allow for more flexibility in detecting heterogeneous spatiotemporal patterns. To further compress the output of the pooling layer, a dense layer was used to further reduce the dimensionality to a fixed number of summary dimensions.

**Figure 3:**
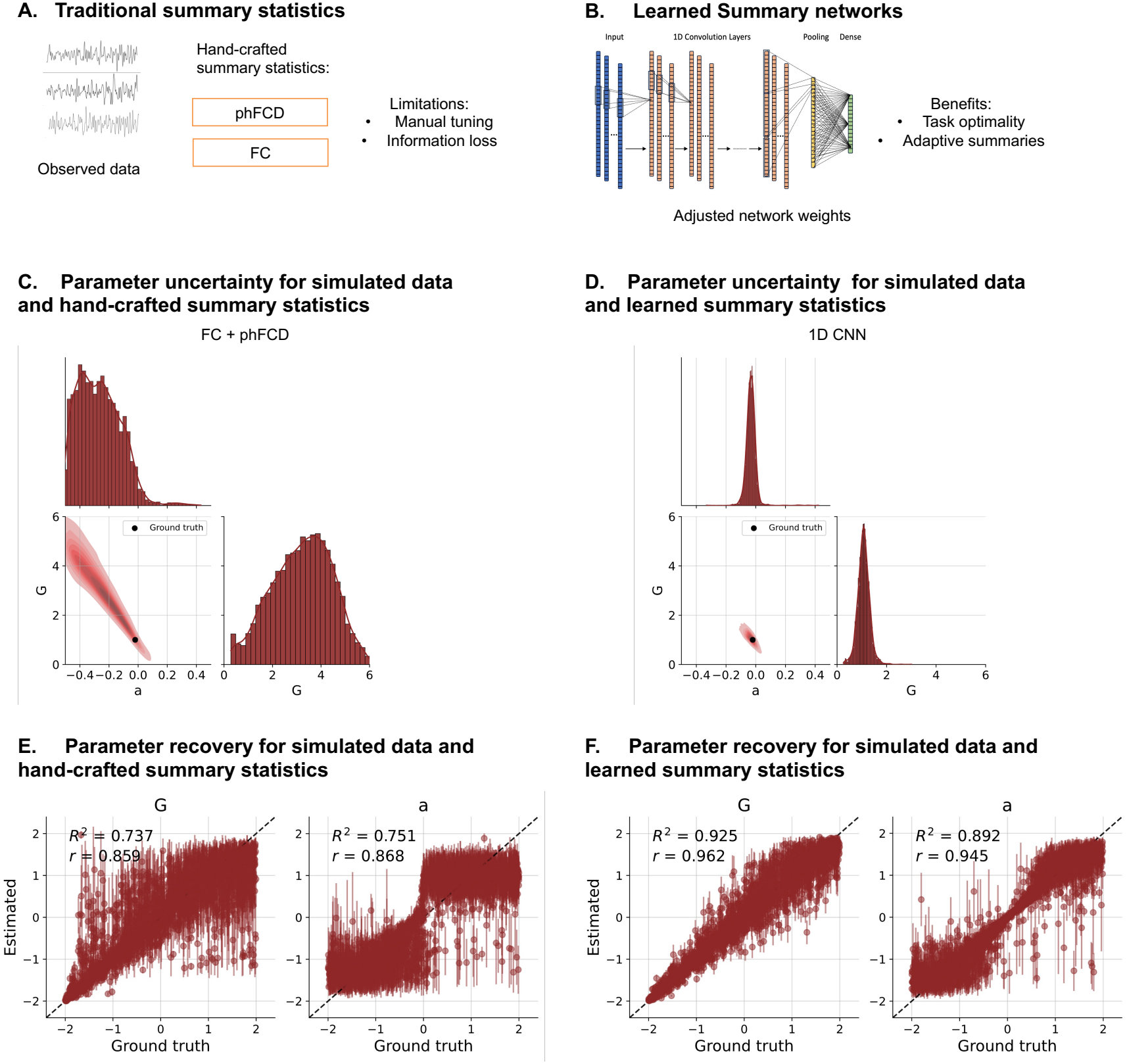
Comparison of data-driven summary network with handcrafted summary statistics. Traditionally summary statistics are crafted manually by expert respectively domain knowledge (A). In contrast, learned summary networks are learned as a latent space representation of the underlying data (B). Comparing the 1D CNN summary network (D) with the handcrafted summary statistics (C) we see that the distributions are more peaked and less uncertain in the case of the summary network. Panel (E) and (F) confirm this, where the parameter recoveries are plotted for the handcrafted summary statistics and the learned summary statistics.

Comparison with other summary networks (LSTNet, Timeseries transformer) showed a better recovery of ground truth parameters when using the CNN summary network (shown in Supplementary Fig. S3).

We compared the simulation-learned summary network to handcrafted summary statistics by training two separate inference networks: one taking as input conventional precomputed summary statistics, and the other one using an upstream summary network acting on the raw BOLD time series that is jointly trained with the inference network. For the handcrafted statistics, we used the two most commonly used summary statistics describing static and dynamic network properties, i.e., the functional connectivity (FC) matrix and the phFCD matrix. Both were concatenated into a single vector used as input to the invertible network. Figure 3E+F shows that the inference network trained with the CNN summary network is able to recover the parameters better than the one employing handcrafted summary statistics, as the obtained posterior samples are closer to the true values (*R*^2^ = 0.737 for G and *R*^2^ = 0.751 for a using handcrafted statistics vs. *R*^2^ = 0.925 for G and *R*^2^ = 0.892 for a using CNN, see Fig. 3E,F) and the uncertainty about the true parameters is much lower (Figure 3C+D).

### Posterior predictive checks on empirical data

Although evaluating the models on simulated data is an important step in Bayesian inference, ultimately we were interested in models with optimized parameters that generate data similar to the observed data. Empirical validation, however, is challenging and often neglected in establishing inference methods, but is very relevant to examine model misspecification and closeness to the observed data. We evaluated model fitting by using posterior predictive checks (PPCs). In brief, we used the experimental data *x^obs^* to infer the posterior distribution for this dataset *p*(*θ*|*x^obs^*) using the pre-trained summary network and then used the inferred parameters to generate data from the simulator which we then compared with the handcrafted summary statistics in whole-brain modeling, the FC and phFCD.

To compare the simulated FC to the experimental FC we used the structural similarity index measure (SSIM) [15], which balances euclidean distance and correlation between two images. The Kolmogorov-Smirnov (KS) distance was used to compare the two phFCD matrices.

We computed the two statistics by running the inference process for all 94 subjects in our empirical fMRI data, drawing 20 samples from each subject’s posterior and comparing the set of simulated summary statistics to the empirical ones. As expected, model fitting is more challenging when compared to fitting pure simulated data, as unknown data characteristics and stochasticity play a role. For the FC, we observed that no model was able to reach previously reported 1-SSIM optimal values in the range of 0.6-0.7 [16, 17]. To rule out that this is an issue with our framework, we compared our model fitting statistics of the homogeneous parameterization with a grid search approach. Finding optimal parameters with grid search over the whole parameter space only yields minor fitting improvements in terms of FC compared to ABI, with a mean paired difference of 0.031 (1-SSIM ABI homogeneous - 1-SSIM Grid search). This suggests that the suboptimal FC fit reflects a more fundamental limitation, which we discuss later.

ABI allowed us to evaluate the fit across different model architectures and especially across computationally more expensive models such as the community and the heterogeneous model in an efficient way, which will be discussed in the next section.

### Bayesian model comparison across architectures

First, we compared the statistics of model fitting using the handcrafted summary statistics, across the three different model architectures. For the community model, the FC fit was comparable to the homogeneous model, while the phFCD fit was better. For the heterogeneous model, the FC was slightly worse compared to the other two models. To ensure that the differences in fit are not driven by ill-specified handcrafted summary statistics, we established Bayesian model comparison (BMC) to evaluate which model best represents the empirical data.

To corroborate or refute these results, we additionally evaluated the results of the amortized BMC with BayesFlow for comparing competing model architectures via posterior model probabilities (PMP) networks and a target dimension of 40. Based on the BMC, the model ranking (cf. Figure 4 panel B) was determined as follows by decreasing consistency to the underlying data: Community, heterogeneous and homogeneous (similar low PMP value distributions), with the community model having by far the highest PMP. Supplementary Figure S4 and S5 provide further information on empirical cumulative distributions and training loss.

**Figure 4:**
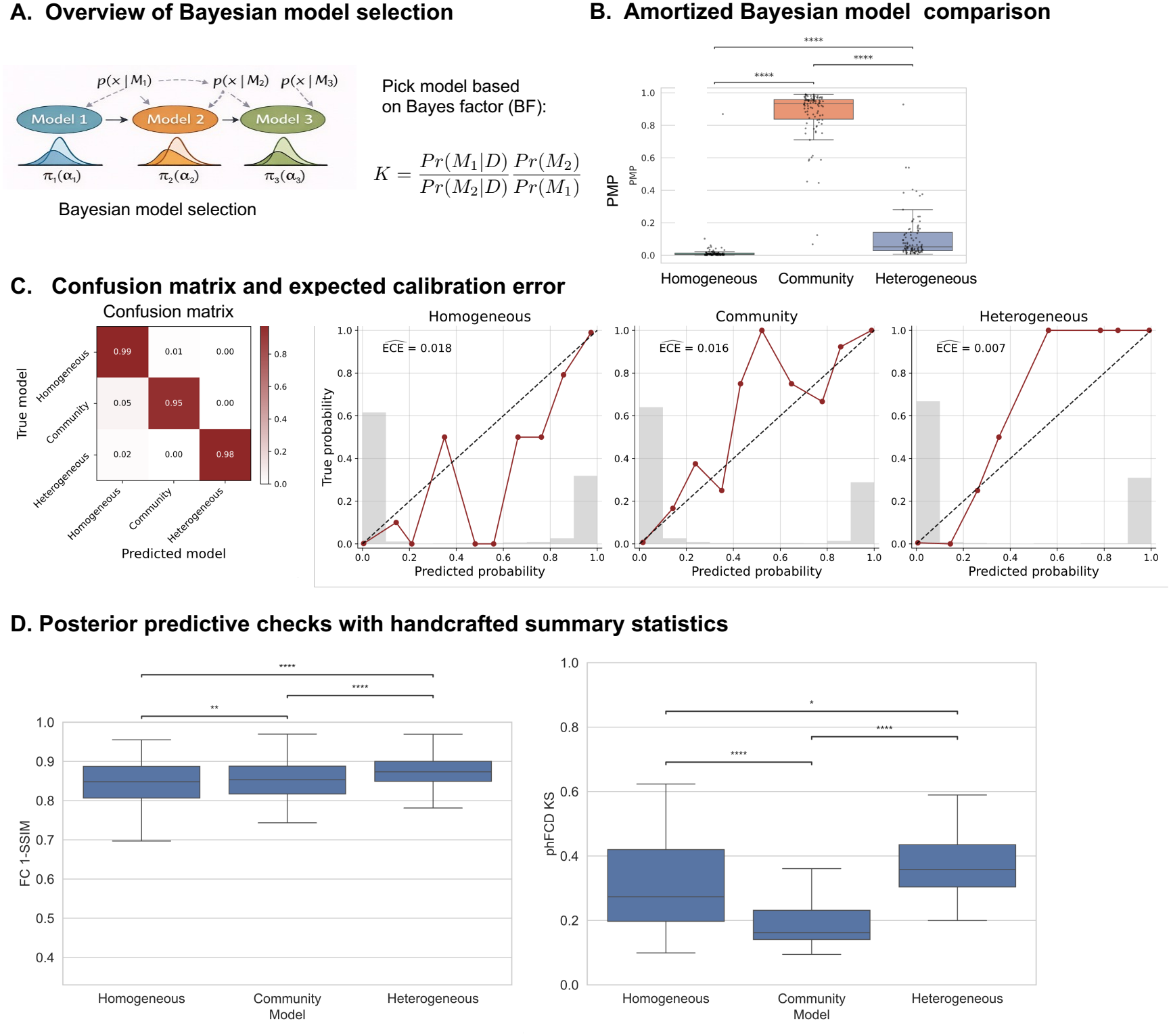
Empirical data validation and amortized Bayesian model comparison. To assess which of the whole brain models‘ parameterization leads to the best fitting results, we employed the concept of Bayesian model selection (A) using amortized Bayesian model comparison in BayesFlow employing the PMP network, which approximates Posterior Model Probabilities of our experimental data (B). For the summary network we chose the homogeneous CNN summary network. (C) Corresponding confusion matrix, as well as the individual expected calibration errors (ECEs) values for the three different whole brain model parameterizations. (D) Posterior predictive checks for the individual models. Boxplots of the FC (1-SSIM) and phFCD KS reveal that the community model attains the best fit. Statistical tests between the models were performed using Wilcoxon signed-rank tests (Bonferroni-corrected).

### Data-driven post-inference adaptation of connectomes

Shrinkage and z-scores for the three model architectures are comparable, cf. Figure 2.

However, visual inspection of the empirical and simulated FCs of individual subjects across all architectures showed that the interhemispheric connections were not recovered irrespective of the model architecture used (Figure S1). By comparing the FC matrices, we could observe that, while all models were able to recover the global correlation between brain areas, the specific structure of the subjects’ experimental FC was not recovered completely, irrespective of the model architecture used. This was possibly due to known underestimation of SC matrices, the SC-FC discrepancy in structure, and the use of an averaged SC.

In an exploratory analysis, we evaluated three post-inference adaptations to adjust for interhemispheric connections by either replacing the inferred interhemispheric connection strengths of the fitted community model with twice the value of their intrahemispheric counterparts (see Methods: Data-driven adaptation of connectomes), by inferring coupling parameters for each community (in analogy to inferring bifurcation parameters), or by adjusting individual connections in a data-driven way by estimating the effective connectivity (EC).

We visually and statistically compared these approaches using the 1-SSIM for FC and KS distance for phFCD for all subjects in Figure S1D. We observed that setting the interhemispheric G values to double the values of their intrahemispheric counterparts marginally improved the fit of the model, but still did not reveal the structure present in the empirical FC. By computing the EC after parameter inference, we achieved a much better fit for the FC, which was also confirmed by visual inspections of the simulated FC (Figure S1C). This supports the interpretation that the discrepancy between our optimal model fit values and previously reported ones in terms of SSIM could be attributed to the use of an averaged connectivity matrix, which resulted in the loss of subject-specific connectivity strengths.

However, the FC-centric adaptation does not guarantee a good fit of other handcrafted summary statistics. Looking at the phFCD in Figure S1C+D, we observed that using the individualized EC approach, the spatiotemporal fit declined, as indicated by the higher KS distance. Thus, when using this approach, one should therefore carefully consider whether in a specific use case a more accurate fit of the FC or the phFCD is desired.

### Computational cost comparison across inference approaches

Lastly, we estimated the computational cost for all inference approaches. A full runtime comparison of the different models is shown in Table 1. The homogeneous model was trained with a batch size of 64 and 1000 training iterations for 10 epochs, while the community and heterogeneous model were trained for 30 epochs. Training for longer epochs did not improve fitting (not shown). For the homogeneous model, we were able to compare the cost of ABI with grid search, with both approaches resulting in about 3 hours compute time for 100 datasets when using FC only for fitting. Inference with phFCD resulted in a computation time of about 25 hours, whereas ABI needed about 3 hours in total. For more complex architectures (i.e., community or heterogeneous model), ABI inference took only a few seconds for the whole dataset, and training (4–16 hours) remained feasible.

**Table 1:** Runtime comparison of different methods. For multiple parallel inference tasks, we can make use of parallelization over multiple cores. For training we used a single GPU (NVIDIA A100 80 GB) and 20 CPU cores (AMD EPYC 7443 2.85 GHz) for simultaneous data generation and inference tasks.

| Model | Training | Inference | Inference (100 subjects) |
|---|---|---|---|
| Grid search homogeneous FC | - | 36min | 3h |
| Grid search homogeneous phFCD | - | 5h | 25h |
| BayesFlow homogeneous | 2.6h | 0.5s | 2.8s |
| BayesFlow community | 4.3h | 0.6s | 5.2s |
| BayesFlow heterogeneous | 16h | 1.6s | 13.2s |
| BayesFlow inference + ind. EC | - | 2.2min | 10.1min |

## Discussion

In this study we extend the application of ABI for WBMs by i) evaluating accuracy, reliability, and computational efficiency of ABI compared to grid search, ii) introducing a neural network as a summary statistic and demonstrating its superior performance for parameter inference in contrast to handcrafted summary statistics describing static and dynamic network features (i.e., FC and phFCD), and iii) using BMC to evaluate different parametrizations of the same model with varying levels of parameter complexity.

We first discuss the general applicability and limitations of ABI for WBMs, based on our extensive evaluation and taking previous studies into account. We chose to employ ABI based on NPE, as NPE enables full amortization in the inference phase and rapid generation of corresponding posterior samples, making it suitable for neuroscientific data with many new data samples. Given our preference for amortized inference and integration of simulation-trained summary networks into the inference model’s training process, we opted not to pursue alternative Bayesian parameter inference methods such as Approximate Bayesian Computation based on sequential Monte Carlo [18] or synthetic likelihoods [19].

As demonstrated in this study, the performance of ABI critically depends on the choice of summary statistics. Summary statistics focusing on static network structure (like FC) and their dynamical changes (like FCD or phFCD) are easy to compute, can be applied to stochastic time series, and provide interpretability. Thus, these network-based time series descriptors are the most popular summary statistics used for grid search in WBM studies. To our knowledge, our study is the first to show an advantage of data-driven, simulation-learned summary statistics based on neural networks for parameter inference (here: CNN) of complex and multidimensional neural activity data. While this fully data-driven approach comes at the cost of interpretability, it substantially improves the accuracy and uncertainty reduction of parameter inference compared to handcrafted summary statistics.

Apart from CNNs, we considered alternative neural network architectures, i.e., a hybrid convolutional-recurrent network called LSTNet [20] and an architecture that couples self-attention blocks [21] with Time2Vec embeddings [22]. However, the CNN-based summary network outperformed the other architectures in accuracy and uncertainty reduction, when applied to high-dimensional stochastic neural activity data.

Although our CNN outperformed the alternative neural network architectures, we acknowledge opportunities for further optimization. Specifically, while the sparsity introduced through the dilated convolutional layers could help in mitigating fitting noisy artifacts and overfitting of artifacts only present in the simulated data, it risks omitting local features that are present in the empirical neural activity data. Additionally, the choice of the dilation factors requires careful calibration when applied to datasets with a different temporal resolution.

The same principle applies to the temporal pyramid pooling layer, where the number of pooling windows should take into consideration the temporal resolution of the fMRI signal, the receptive field of the dilated convolutional layers, and the total duration of the time series. The pooling layer enables amortization over neural activity time series of different lengths and is not as restrictive as a global pooling layer in capturing both long- and short-range features. However, the splitting of time series into smaller segments of fixed length with arbitrary cut off points risks fragmenting continuous dynamic brain states that might span across a boundary set by the pooling layer. Further research could evaluate how different combinations of network architectures, such as dilated convolutional layers in combination with temporal self attention layers [23] instead of a pooling layer, could further optimize feature extraction.

Data-driven feature extraction of neural activity data is not new and is commonly used in machine learning for classification tasks. For instance, independent and principal component analyses are widely used to reduce dimensionality of neural activity time series [24]. Neural networks to reduce dimensionality are typically learned by minimizing either a supervised classification loss [25] or a reconstruction loss (for variational autoencoder architecture [26]). In contrast, the joint learning of both a summary network and an inference network in our ABI framework ensures that the extracted features across both networks are the most informative for the inferred model parameters.

As an inference network, we used conditional normalizing flows ([3]) that represent bidirectional functions between an easy to sample latent distribution and the posterior, conditioned on the summary statistics from a given input dataset to yield dataset-specific posteriors. Alternative network architectures for ABI exist, such as flow matching [27] or diffusion models [28], and in theory, these might yield better posterior approximations for complex problems. However, we opted to use the standard architecture with normalizing flows, as implemented in the BayesFlow framework [3], for their computational benefits. The focus of our study was not on complex model and parameter posteriors, but instead on the design of appropriate summary statistics for high-dimensional neural activity data. Thus, we do not expect more complex inference networks to yield substantially better inference. Further research could evaluate the effect of different network architectures used as inference networks.

After establishing the superior performance and computational efficiency of CNN-based summary statistics, we used the enhanced ABI pipeline to compare three model architectures with varying levels of model complexity, ranging from two to over hundred parameters. Crucially, we developed a novel data-driven model architecture between these two extremes with groupings of parameter values based on community-based network measures. While general accuracy and reliability of parameter inference was comparable across model architectures when evaluated on simulated data, we discovered several challenges when inferring parameters and model probabilities from empirical neural activity data. Handcrafted summary statistics gave only partly consistent results across architectures. Specifically, FC fit was similar for the homogeneous and community model and worse for the heterogeneous model. The community model had the best phFCD fit. In contrast, our BMC utilizing a high-dimensional data descriptor based on a neural network showed a clear preference for the community model, with the highest model probability in relation to the empirical data, without the need to focus on one data dimension (i.e., one summary statistic). Our study thus underlines the importance of empirical validation, which uncovers model misspecification, and of data-driven model selection for appropriate model complexity [29].

Lastly, our findings caution against blind use of global summary statistics without a thorough visual quality check of modeling results. We highlight the commonly encountered but underreported finding of how modeling brain dynamics on top structural connectivity suffers from a critical limitation in representing interhemispheric connectivity weights within FC. This issue could not be fixed by increasing the strength of connections. Several studies have used data-driven adjustments of SC based on iteratively computing EC to be used as a baseline connectome for the model instead of SC [30, 10]. We implemented the same post-inference step by adjusting SC weights based on EC. The EC-based adjustment improved the FC fit, suggesting that the poor FC fit is largely due to the insufficiently informative input data (i.e., group-averaged SC with underestimation of interhemispheric connections) and not due to the inference procedure (i.e., ABI) on its own. We emphasize the need for continuous method development with strategies to mitigate incomplete simulation connectivity dynamics based on SC matrices that are not fully representative of polysynaptic connections and further develop diffusion weighted imaging acquisition and estimation techniques.

In summary, ABI with learned summary statistics enables fast, uncertainty-aware fitting of WBMs to large datasets, and amortized BMC allows selecting WBM architectures at appropriate complexity levels.

## Material and Methods

### Dataset description and processing

To establish our pipeline, we used a widely used and established high-quality version of the Human Connectome dataset, as described in [2]. In brief, we used the preprocessed left-right phase-encoding runs of the 100 unrelated subjects’ resting-state fMRI dataset (54 women, 46 men) from the Human Connectome Project (HCP) [31], with about 15 minute duration of the fMRI time series and a repetition time of 0.72 seconds. Data from six subjects were removed as the resulting FC matrices had at least one undefined value (not a number). Details of the study design and the preprocessing pipeline can be found in [32]. Time series of 100 regions were obtained by applying the Schaefer parcellation, which optimizes local gradient and global similarity measures of the fMRI signal [33].

To obtain the structural connectivity matrix depicting the anatomical connections between brain regions, we used an average structural connectome (SC) preprocessed and made available by the Lead-DBS software package [34]. The SC depicts the number of fibers between regions. It is derived from an independent diffusion MRI dataset from the HCP, with a subset of 32 participants acquired at the Massachusetts General Hospital. For further details regarding the preprocessing of functional and structural MRI data, cf. [2].

The empirical and simulated neural activity time series were preprocessed in the same way by bandpass-filtering between 0.008 Hz and 0.08 Hz and z-scoring each sample (across regions and time points to preserve regional differences).

### Whole-Brain Network Model

For generating simulated fMRI data we used the Hopf model, one of the most widely used models to simulate BOLD signals based on the normal form of a supercritical Hopf bifurcation [1]. The Hopf model simulates dynamics of a brain region *i* by two coupled nonlinear stochastic differential equations:

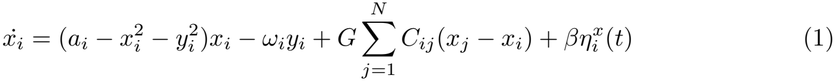

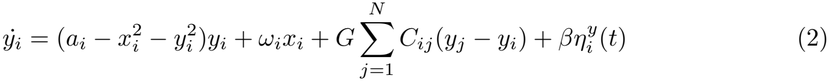

where *ω_i_* = 2*πf_i_* is the natural frequency of the *i*-th brain region, which is empirically determined by the peak frequency *f_i_* of the power spectrum of the band-filtered BOLD signal in the filtered 0.008-0.08 Hz range. *C_ij_* are the connection strengths between brain regions, given by *SC* and scaled by the global coupling parameter *G* to scale the dynamical system’s overall synchronization. Additive Gaussian noise *η* with standard deviation *β* = 0.02 is added to the system to account for the stochastic nature of the BOLD signal. The dynamical behavior of each brain region is determined by the bifurcation parameter *a_i_*. For *a_i_ <* 0 we observe noisy behavior due to the added Gaussian noise around a stable point, for *a_i_ >* 0 the system exhibits stable limit cycle oscillations with frequency *f_i_*, corresponding to synchronous neural oscillations. The sampling interval of 0.72s matches the repetition time of the empirical fMRI data.

### Model architectures

We considered three different model architectures, which differ in the level of model complexity and heterogeneity of neural dynamics across brain regions.

- **Homogeneous model:** All brain regions share the same bifurcation parameter, *a_i_* = *a*, i.e., we estimate two global parameters *θ* = (*a, G*).
- **Heterogeneous model:** Each brain region has its own bifurcation parameter, i.e. we estimate *N* + 1 parameters, *θ* = (*a*_1_*, …, a_N_ , G*), resulting in 101 parameters.
- **Community model:** Brain regions are grouped into *K* = 4 communities and all brain regions within a community share the same parameters, resulting in K + 1 = 5 parameters. As we developed the community model with a new architecture, we will further explain it below.

For the homogeneous and community model, we used the same uniform priors for the bifurcation parameters a between -0.5 and 0.5, while the variability of the heterogeneous model priors for a was higher with values between -3 and 1. All models used the same uniform prior for the global coupling value between 0 and 6.

### Community model

The community model clusters brain regions into *K* communities with similar network properties. For community detection we applied the Louvain algorithm [35] as implemented in the Brain Connectivity Toolbox [36] to the average FC matrix over all subjects. As the algorithm is stochastic, every iteration of the clustering results in slightly different communities. To make the clustering more robust we first performed hyperparameter tuning of the resolution parameter that controls the granularity of the clustering (cluster sizes) by maximizing the adjusted Rand index between 20 replicate clustering results using the same resolution parameter. Afterwards we used consensus clustering [37] over 100 iterations with the optimized resolution parameter to obtain a consensus partition of the network. We further removed small communities with 10 or fewer nodes, by merging them with the nearest community, as measured by FC.

### Data-driven adaptation of connectomes

As a known problem of WBMs based on SC, models are not able to recover the whole individual structure of the subjects’ FC matrices, especially of interhemispheric connections.

We explored three simple SC correction techniques and evaluated the improvement of hand-crafted summary statistics.

First, we strengthened the interhemispheric connections, which are often underestimated with DTI imaging [38, 39], by doubling their values in the structural connectivity matrix. Sip et al. [40] used a similar approach and achieved a better static fit by this rescaling. Within the community model, we inferred the single coupling parameter *G* as before and set the coupling of all interhemispheric connections to twice this value, i.e.,

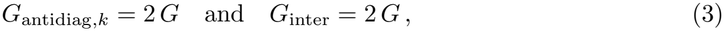

where *G*_antidiag*,k*_ scales the interhemispheric connections within community *k* and *G*_inter_ scales the interhemispheric connections between communities.

As an alternative, we inferred different coupling parameters for each community. For each community, we inferred a different bifurcation parameter *a_k_* and two different coupling parameters *G_k_* and *G_antidiagk_* . *G_k_* scales the within community connections of the intra-hemispheric connections, while *G_antidiagk_* scales the within community connections of the interhemispheric connections (See Figure 2E for a visualization of the resulting mask). Additionally, we estimated *G_intra_*, which scales the intra-hemispheric connections between the communities, and *G_inter_*, which scales the interhemispheric connections between the communities, such that the final connectivity matrix is given by

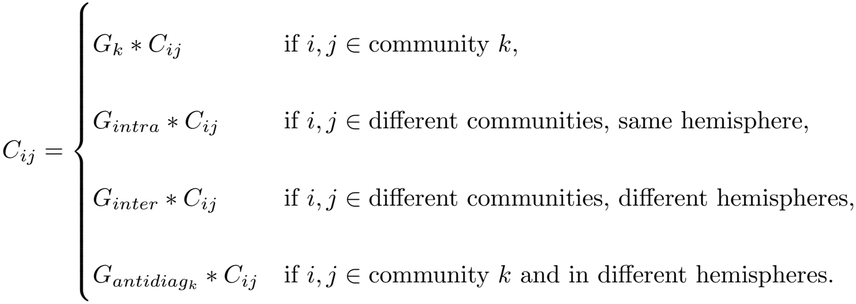

This resulted in a total of *K* ∗ 3 + 2 = 14 parameters to be inferred.

Lastly, we calculated the effective connectivity (EC) to correct the SC. EC measures the effect of one brain region on another by detecting differences at different times in the signals [41, 42]. The key idea is to compute the FC and a time-lagged version *FC^τ^* , by computing the FC at time *t* and time *t* + *τ* , where *τ* is the time needed for one region to influence the BOLD-signal of another region (typically *τ* = 6*s*). We started with the (by the coupling parameters) scaled structural connectivity matrix as an initial guess and iteratively computed the effective connectivity by minimizing the distances between the observed FC and time-lagged FC and the simulated counterparts:

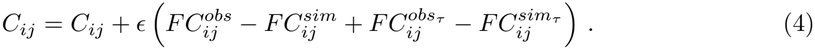

Here, *ɛ* is a small constant that determines the step size of the update, in our case *ɛ* = 0.005. We also only updated connections that are non-zero in the structural connectivity matrix, except for the anti-diagonal values, which correspond to the connections between analogous brain regions in the left and right hemisphere, as these contralateral connections are often missing in DTI derived structural connectivity matrices [42].

We decided to train the model as before with the averaged structural connectivity matrix, but then, in an additional step after inference, to use the estimated parameters to compute the individualized EC. The SC matrix served as the initial guess for the effective connectivity, which was computed iteratively by equation (4).

### Summary statistics

To validate our model using empirical data, we compared the simulated and empirical data based on two a-priori defined summary statistics that are widely used by WBM studies [2, 1], FC and the phase FC dynamics (phFCD). FC is the most commonly used descriptor of brain activity and represents the average co-activation of brain regions. It is a static network measure given by the Pearson correlation of the time series of two brain regions, which yields a symmetric *N* × *N* matrix, where *N* is the number of brain regions. Similarity of two FC matrices is determined by the structural similarity index measure (SSIM) [15] (SSIM of 1 means perfect similarity, 0 means no similarity). This metric has been shown to balance between correlation and Euclidean distance of two matrices and is defined as follows [16]:

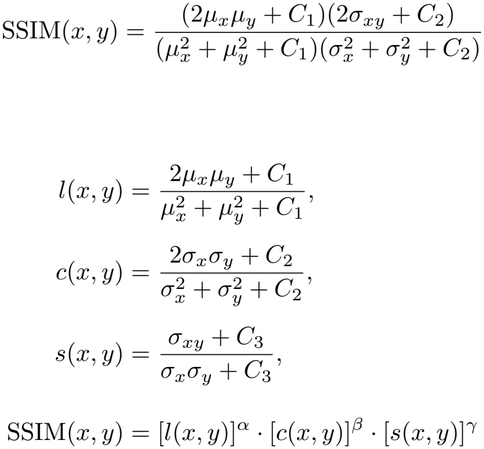

To ensure a faithful representation of dynamical network characteristics, we calculated the phase functional connectivity dynamics, phFCD [43], by computing the Hilbert transform of the time series of each brain region *ϕ_n_*(*t*). Given these BOLD phases, the instantaneous phase synchrony between two brain regions *n* and *m* is given by their phase difference Δ*ϕ_nm_*(*t*) = |*ϕ_n_*(*t*) − *ϕ_m_*(*t*)|. Taking the cosine, this yields, for every time point *t*, a *N* × *N* matrix,

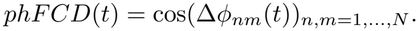

The final *n_t_* × *n_t_* matrix is obtained by computing the cosine similarity between the phFCD matrices at different time points *t* and *t^′^*. Two phFCDs are compared using the Kolmogorov-Smirnov distance between the empirical and simulated matrices.

### Bayesian Inference

To estimate the model parameters, we used a Bayesian approach [44]. The key idea is that, by combining a prior distribution on the parameters with the observed data (i.e., the likelihood), we can update our beliefs about the parameters and obtain a posterior distribution, which is usually narrower than the prior distribution due to the additional information given by the observed data.

Crucially, the posterior quantifies the uncertainty of individual parameter estimates, conditioned on the data. More formally, let *θ* be the parameters of the model and *x* our observed data. Then, the posterior distribution is given by Bayes’ theorem:

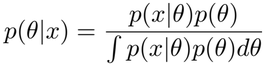

where *p*(*θ*) is the prior distribution, which covers the whole range of a priori plausible parameter values. The distribution *p*(*x*|*θ*) represents the likelihood of observing data *x* given the parameters *θ*. The denominator, often called marginal likelihood or evidence, is the probability of observing the data *x* under all possible parameter values. One key challenge of applying Bayesian approaches to modeling is that evaluating the posterior distribution analytically is challenging due to the often intractable form of the likelihood *p*(*x*|*θ*). Our simulator (here: Hopf model) implicitly defines the likelihood, as we generate realizations *x* ∼ *p*(*x*|*θ*) by running our simulator with different parameter values *θ*, leading to high computational complexity.

As a solution, instead of using the implicit likelihood from running the simulator, we resort to Simulation-Based Inference (SBI) methods.

### Neural posterior estimation

Instead of using computationally expensive approximate Bayesian computation methods, we employed *amortized Bayesian inference* (ABI) using the BayesFlow framework introduced in [11]. ABI separates inference into a computationally intensive training phase based solely on simulated data and a subsequent inference phase, during which posterior distributions for new observations can be obtained within seconds. Consequently, the training cost is amortized across many inference tasks, making ABI particularly suitable for large-scale datasets.

We specifically used *neural posterior estimation* (NPE), which learns an approximation of the posterior distribution

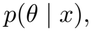

rather than a point estimate of the parameters. In contrast to supervised regression methods, NPE provides the full posterior distribution and therefore quantifies parameter uncertainty. BayesFlow implements NPE using two trainable components: a *summary network*, which compresses the observations into informative latent representations, and an *inference network*, implemented as a conditional normalizing flow [3].

#### Summary network

The observed multivariate time-series data *x* are typically high-dimensional and may vary in length. Therefore, the observations are first processed by a summary neural network

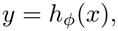

with learnable parameters *ϕ*. The summary network maps the raw observations to a fixed-dimensional latent representation *y*, replacing manually designed summary statistics commonly used in classical simulation-based inference. During training, the network automatically learns summary features that are most informative for parameter inference.

#### Inference network

The latent representation *y* is subsequently passed to an inference network that approximates the posterior distribution

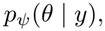

where *ψ* denotes the trainable parameters of the inference network.

The inference network is implemented as a *conditional normalizing flow*, i.e., an invertible neural network consisting of coupling layers. It learns a bijective transformation between the posterior distribution and a simple multivariate Gaussian base distribution. Specifically, the flow learns the invertible mapping

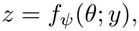

where

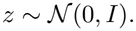

During training, the flow is evaluated in the forward direction, transforming posterior samples into the Gaussian latent space while maximizing the likelihood of the transformed samples. During inference, the learned mapping is inverted: samples are first drawn from the Gaussian base distribution and subsequently transformed back to the parameter space according to

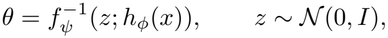

yielding samples from the approximate posterior.

#### Training

The parameters of both the summary network and inference network are optimized jointly by minimizing the Kullback–Leibler divergence between the true posterior and its approximation,

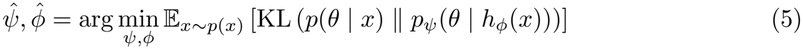

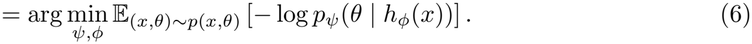

Training pairs (*θ, x*) are obtained by repeatedly sampling

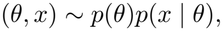

where the observations are generated directly by the simulator.

#### Amortization and online learning

A major advantage of ABI is that the neural networks learn a global approximation of the posterior over the entire parameter space rather than solving each inference problem individually. Consequently, once training is complete, posterior distributions for unseen observations can be obtained without retraining, making inference highly efficient.

Training is performed using an online learning strategy. Instead of generating and storing a large fixed simulation dataset, new batches of parameter–data pairs (*θ, x*) are simulated on the fly during optimization and discarded after each parameter update. This avoids repeatedly presenting identical training examples to the network, reduces memory requirements, and enables effectively unlimited training data, provided that the simulator is sufficiently fast.

### Summary and Inference Network architectures

For the homogeneous model we used the same CNN summary network as introduced previously for parameter inference. Specifically we employed a combination of a dilated convolutional neural network with temporal pyramidal pooling layer to extract informative features for the neural time-series data. For the other two model architectures, we needed to adapt the developed CNN network to account for the different degrees of freedom. For the community model, we employed the same CNN-block as described above for each Louvain cluster separately and concatenated the outputs of the individual CNN-blocks (See Figure S2B).

For the heterogeneous model, we adapted the summary network to be able to infer local bifurcation parameters *a_i_* for each brain region. We therefore used a TimeDistributed layer in TensorFlow that applies the same CNN summary network to each brain region separately. The main advantage is that the network parameters are shared across all brain regions, meaning that a single summary network is trained on all nodal time series but applied separately to each brain region. The output of the TimeDistributed layer is then concatenated into a single vector that is again passed to a final dense layer to produce an output of size 256.

The inference network was of the same type (spline coupling layers) for the homogeneous and community model, with six and eight layers, respectively, and with default hyperparameters. For the heterogeneous model, we replaced the spline coupling layers with affine coupling layers, in order to reduce the number of network parameters.

### Evaluation measures

#### Simulation-based calibration

A common test for computational faithfulness is to apply simulation-based calibration (SBC) [13]. SBC tests the assumption that the data-averaged posterior should be equal to the prior distribution, i.e. the following integral holds:

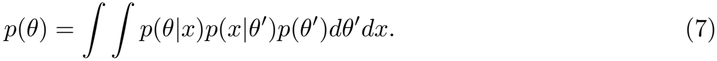

SBC is established (Eq. 7) through a three-step procedure:

- Sample parameters: *θ^′^* from the prior distribution *θ^′^ p*(*θ*)
- Generate data from the simulator (likelihood): *x* - using the sampled parameters: *θ^′^*: *x p*(*x*|*θ^′^*).
- Inference on simulated data: Draw samples from posterior distribution: *θ_i1_^L^ p*(*θ*|*x*).

Repeating the procedure many times yields a Monte-Carlo estimate of Eq. 7.

When Eq. 7 holds, the prior parameters should equally frequently occur at every location within the posterior, which can be tested with the rank statistic of the prior sample relative to the posterior samples:

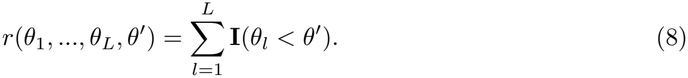

If Eq. 7 holds, the ranks should be uniformly distributed over the integers [0*, L*]. Deviations from the uniform distribution indicate inaccuracy of the method and how the posteriors are incorrect, see Supplementary figure S4A for examples of rank comparison cases. The rank statistics for the Hopf models are shown in Supplementary Figure S4.

##### Bayesian sensitivity analysis

Bayesian model evaluation relies on two measures, the posterior z-score and posterior shrinkage in Bayesian sensitivity analysis [45].

The posterior z-score measures how far a posterior estimate is from the reference value (true value in simulation or prior mean) in units of the posterior uncertainty.

More formally,

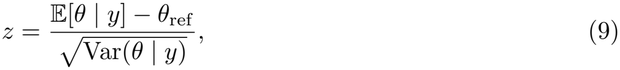

where *θ* is a parameter with prior distribution *p*(*θ*) and posterior distribution *p*(*θ* | *y*) given observed data *y*.

A z − score near zero means the posterior is centered close to the reference value, large magnitudes indicate a systematic bias or a poor fit.

Complementary, the posterior shrinkage measures how much of the posterior distribution contracts relative to the prior.

More formally:

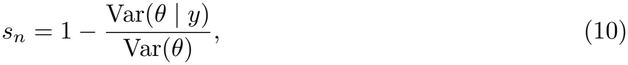

where *Var*(*θ*) is the prior variance and *Var*(*θ*|*y*) is the posterior variance. Values near 1 indicate the posterior is far more concentrated than the prior, while values near 0 indicate little posterior shrinkage, i.e. posterior variance ≈ prior variance.

Large shrinkages indicate that uncertainty is substantially reduced by the data (compared to the prior). Thus, ideally one would observe a large shrinkage (around 1) with a small z-score (around 0). High z-scores with large posterior shrinkage indicate an overfit, a small posterior shrinkage and a small z-score indicate a poorly identified model, and a small posterior shrinkage with a high z-score indicate a prior/posterior conflict (cf. [45]).

Additional checks, namely computational faithfulness (measured by simulation-based calibration) and posterior predictive checks, were performed to ensure the validity of the inferred results. Simulation-based calibration confirms that the inference procedure is statistically well-calibrated by recovering known parameters from repeated simulated datasets. Posterior predictive checks assess model adequacy by comparing observed data with replicated datasets generated from the posterior predictive distribution.

### Amortized Bayesian model comparison

To choose the optimal model from three different model architectures (across different levels of model complexities and number of estimated parameters), we performed Amortized Bayesian model comparison (BMC), as illustrated in [46].

While for parameter inference for different model architectures, individualized summary networks reflecting the relevant data dimensionality were used, we chose the homogeneous CNN as a common, comparable summary network for all three models and for the inference network the PMPNetwork in BayesFlow.

In short, for Bayesian model comparison, a collection of *J* competitive generative models *M* = *M*1, *M*2, …, *MJ* is given. Each *M_j_* is associated with a parameter prior *p*(*θ_j_* | *M_j_*), a model prior *p*(*M_j_*), and a generative mechanism or in our case a Hopf simulator. The joint Bayesian model is defined as:

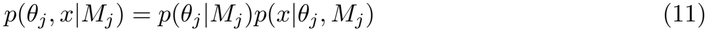

The relative evidence can be computed through the marginal likelihood ratio of two competing models *M_j_* and *M_k_* and defines the Bayes factor *K_j_k* = *p*(*x*|*M_j_*)*/p*(*x*|*M_k_*).

In particular, the PMPNetwork is used to approximate posterior model probabilities (*p*(*M_j_*|*x*)). After training and validation the resulting network can be used to extract PMP values for the individual observations (empirical data).

The resulting posterior model probabilities (PMPs) obtained from the PMPNetwork can be converted under the assumption of equal prior model probabilities directly to the familiar Bayes factors *K_j_k*.

## Ethics declaration

Not applicable - the analysis is based on re-use of existing, openly shared data.

## Acknowledgements

The authors gratefully acknowledge the access to the Unicorn cluster of the University of Bonn, initial contributions by Nahid Hasan, and mentorship and resources by Jan Hasenauer. Data were provided [in part] by the Human Connectome Project, MGH-USC Consortium (Principal Investigators: Bruce R. Rosen, Arthur W. Toga and Van Wedeen; U01MH093765) funded by the NIH Blueprint Initiative for Neuroscience Research grant; the National Institutes of Health grant P41EB015896; and the Instrumentation Grants S10RR023043, 1S10RR023401, 1S10RR019307.

## Code availability

The code will be published after acceptance after publication.

## Data availability

The HCP data is publicly available under https://www.humanconnectome.org/study/hcp-young-adult/document/wu-minn-hcp-consortium-open-access-data-use-terms

