## Supplementary Figures for "Data-driven summary statistics and Bayesian model comparison enhance amortized Bayesian inference of whole-brain dynamical network models"

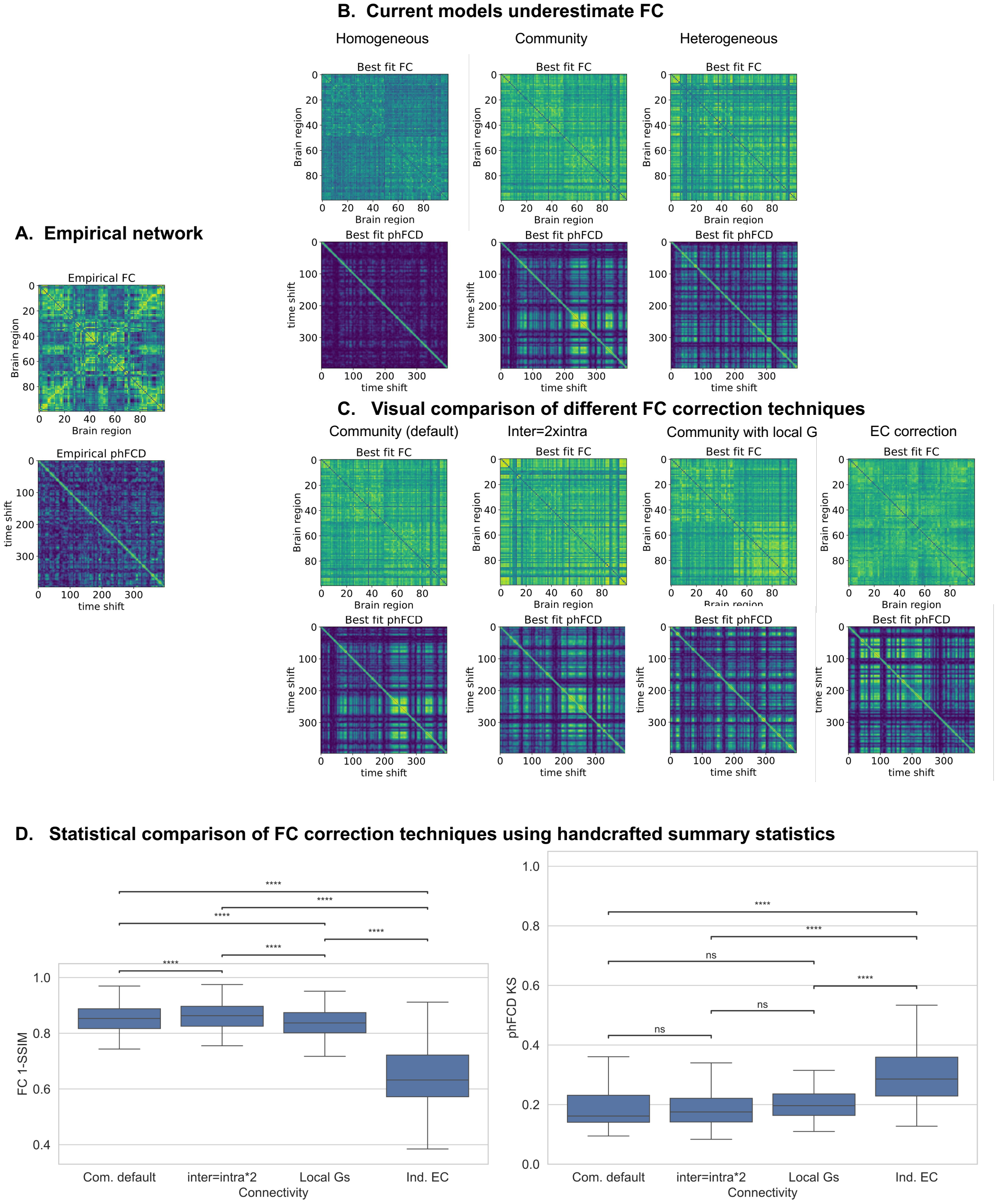


Figure S1: Data-driven enhancement of functional connectivity. Visual depiction of FC and phFCD in a sample subject based on (A) empirical data, (B) the three model architectures, and (C) after data-driven FC adaptations, as can be seen in the second and third column. A statistical comparison of these adaptation techniques shows that FC could be enriched at the cost of lower phFCD fit (D). As is apparent from (C) correcting with local Gs ($> 1$) using the community model does not improve fitting results, thus the default community model and local community model can be regarded with respect to fittings equivalently good or bad.

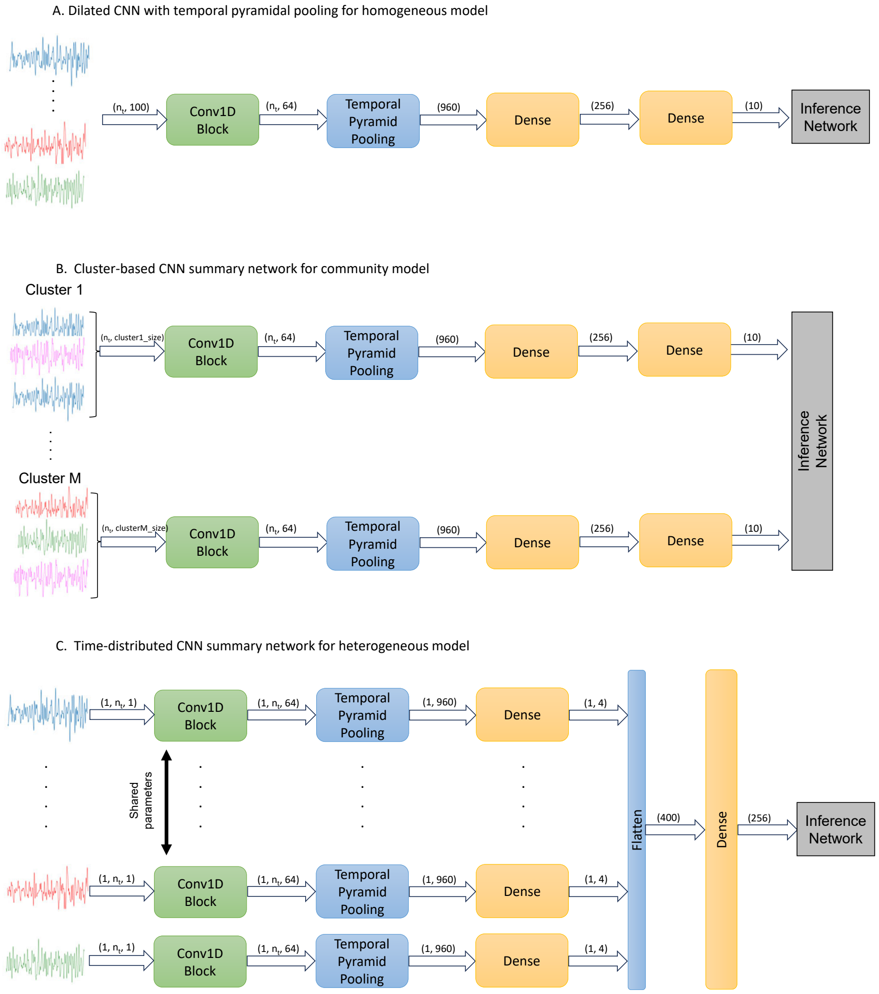



Figure S2: Summary network architectures. A: CNN for homogeneous model B: Cluster-based CNN for community model, C: Time-distributed summary network for heterogeneous model.

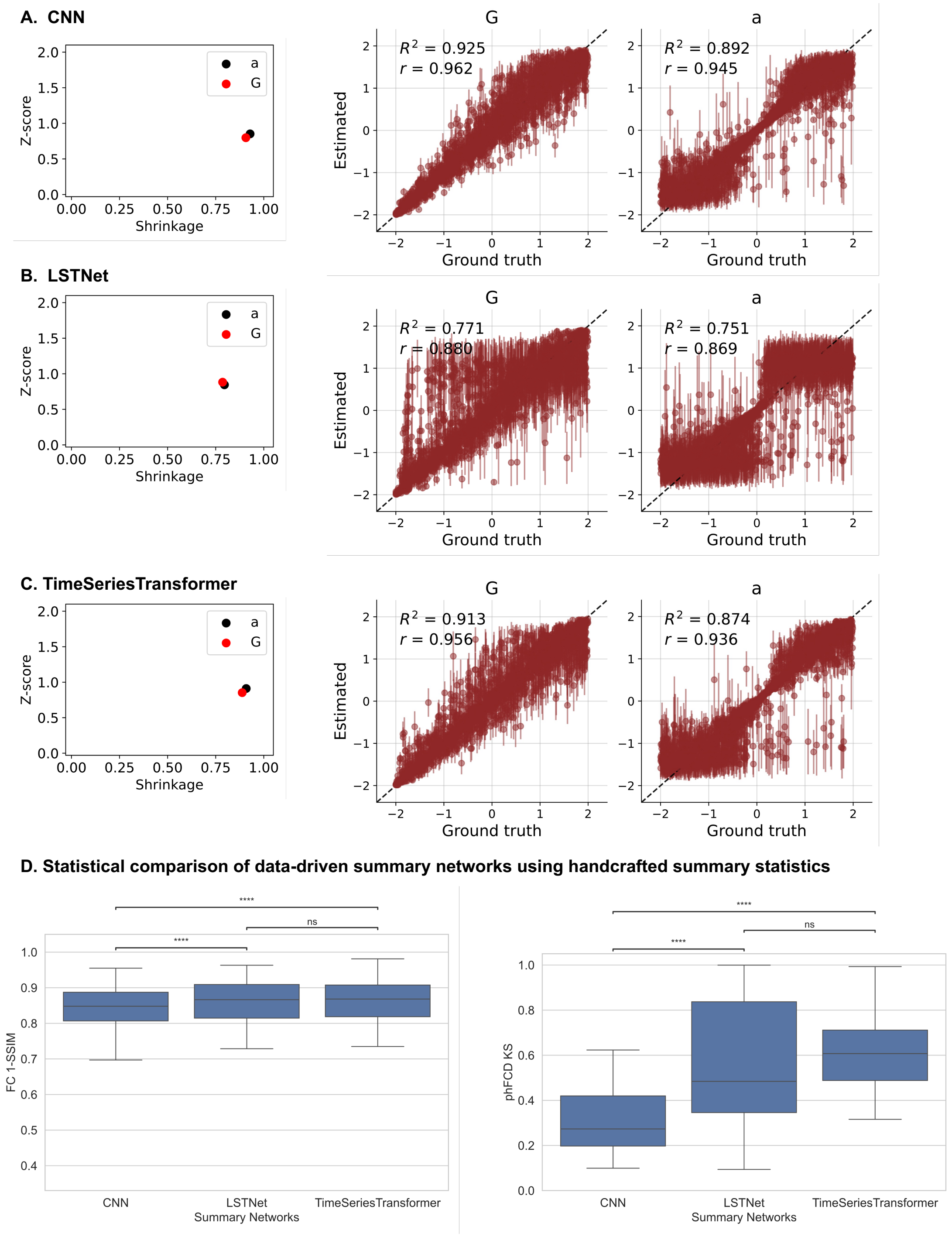


Figure S3: Comparison of different summary net architectures. (A) shows the approach based on the CNN architecture displayed in supplementary figure 2. (B) LSTNet and (C) the TimeSeriesTransformer as implemented in the BayesFlow package (D) Statistical comparison of data-driven summary networks using the FC 1-SSIM and phFCD KS metric

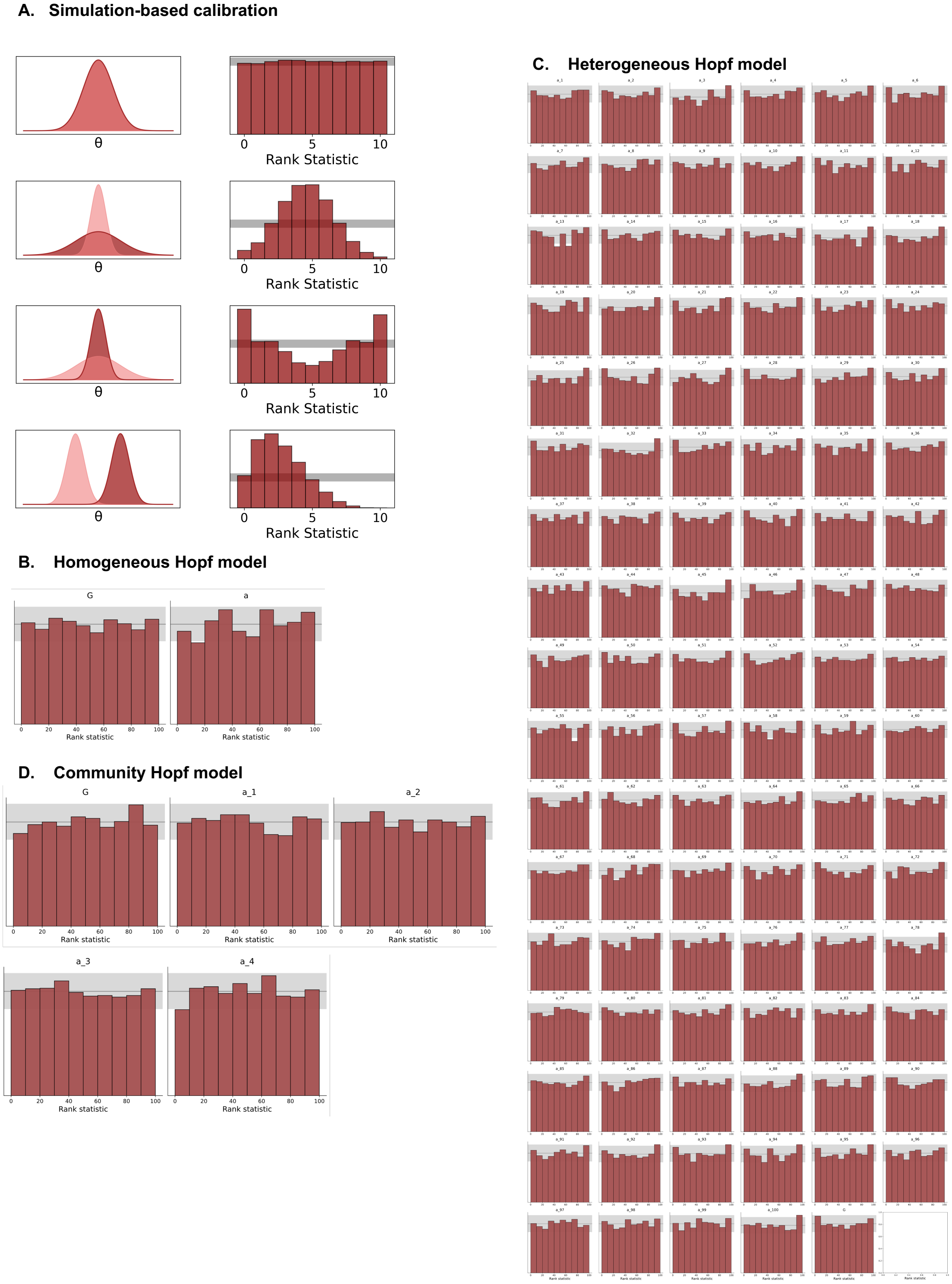


Figure S4: Computational faithfulness for all three models. Panel A adopted from [45] to illustrate how diagnostics can be used to determine quality of calibration. B. Homogeneous model C. Heterogeneous model D. Community model

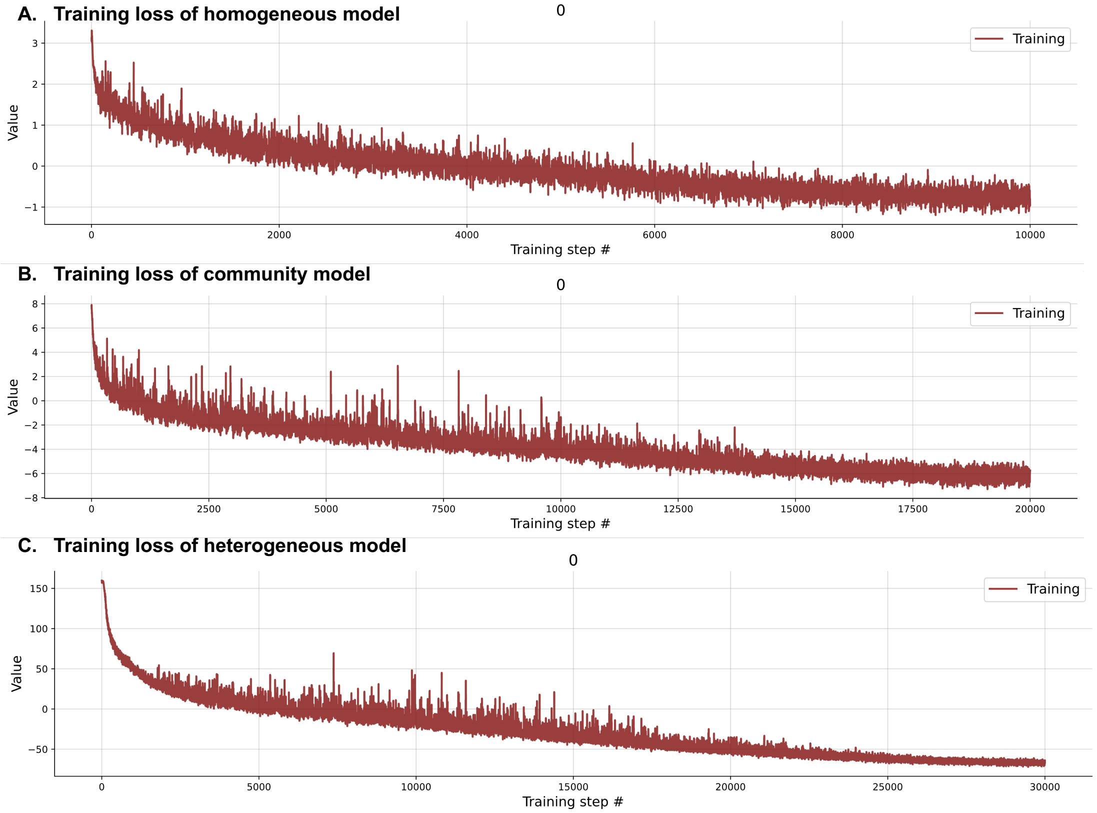


Figure S5: Training losses for the three different model parameterizations. (A) Homogeneous model (B) Community model and (C) Heterogeneous model
